# Isolation of individual neuronal nuclei by single-cell tau pathology in Alzheimer’s disease

**DOI:** 10.64898/2026.12.10.773113

**Authors:** Samuel M. Naik, Katherine S.-M. Brown, Alejandra Garcia-Carrasco, Lauren M. Jeffery, Bowen Jin, Samantha L. Kirkham, Denis S. Smirnov, Bianca N. Rodriguez, Elizabeth L. Hennessey, Samadhi P. Wijethunga, G. Yun Kim, Noel A. Jackson, Elif L. Okyay, Yasmine L. Moussa, Minso Kim, Xuyu Qian, Zinan Zhou, Matthew P. Frosch, Bradley T. Hyman, Derek H. Oakley, August Yue Huang, Michael B. Miller

## Abstract

Tau misfolding is a key pathologic feature of Alzheimer’s disease (AD) and other neurodegenerative tauopathies. Tau ordinarily localizes to the cytoplasmic cellular compartment where it binds microtubules. In AD, insoluble hyperphosphorylated tau aggregates are the major component of a key pathology, neurofibrillary tangles (NFTs). In brain regions with AD tau pathology, NFTs only burden a subset of neurons, for which the cause and pathogenic impact are not well understood. Comparison of individual cells with differential tau pathology may provide insight into disease pathogenesis and reveal novel therapeutic targets. Here we describe a method to separate the nuclei of neurons with distinct tau pathologic states using fluorescence-activated nuclear sorting (FANS). Upon homogenization, we found that AD tau aggregates adhered to the nucleus, as visualized by confocal microscopy, enabling detection by FANS. Furthermore, nuclear preparations showed that tau aggregate signal was highly specific to AD and corresponded to tissue NFT abundance. To confirm the biological origin of FANS-detected tau, we mixed AD and non-AD control samples and demonstrated by genotyping that tau+ nuclei originated from the AD samples, representing the specific tau accumulation status of those neurons (false positive rate <0.3%). Nuclear preparations showed greater yield and shorter processing time than soma preparations, while identifying comparable populations of NFT-bearing neurons. This method allows for the interrogation of human neuronal nuclei based on single-cell tau pathology, enabling rapid-preparation genomic studies to dissect molecular features of neurodegeneration in tauopathies.

## Introduction

Alzheimer’s disease (AD) is a progressive, age-associated neurodegenerative disorder characterized by the misfolding of amyloid-β into plaques and tau into neurofibrillary tangles (NFTs) [3, 16, 34]. Although amyloid-β is thought to initiate disease pathogenesis, tau pathology most closely aligns with clinical symptoms and cognitive decline [26, 33]. As specified by Braak staging, tau deposition correlates with clinical symptom localization, progressing from medial temporal lobe to association cortices and then to primary cortices [2, 3]. In addition to AD, tau aggregation characterizes a diverse range of neurodegenerative diseases, termed tauopathies, where tau is often the primary misfolded protein [40]. In AD, where highly penetrant familial genes support an initiating role for amyloid-β [19, 32, 36, 38], increasing evidence suggests that tau is necessary for amyloid-β-induced neurodegeneration [6, 21, 28, 30, 31]. Together, these findings position tau not merely as a downstream pathological hallmark, but as a potentially critical mediator of neuronal dysfunction, disease progression, and clinical decline in AD and other tauopathies.

Human tau is encoded by the microtubule-associated protein tau (MAPT) gene. Tau primarily localizes to the cytoplasmic cellular compartment and associates with microtubules to serve as a regulator of microtubule formation [41]. In AD tau is hyperphosphorylated, lowering its binding affinity for microtubules and promoting tau aggregation [40]. Tau is proposed to contribute to disease through various potential mechanisms, including cytoskeletal instability, disruption of axonal transport and synaptic function, mitochondrial dysfunction, endoplasmic reticulum stress, and activation of cell death pathways [15, 35, 44]. In AD-involved brain regions, NFTs only burden a subset of neurons, resulting in marked pathological heterogeneity between cells. Neither the cause nor potential pathogenic impact of this variation in tau deposition has been resolved.

Comparison of individual cells with differential tau pathology may provide insight into disease pathogenesis and reveal therapeutic targets. Some existing techniques may be applied to this question, such as laser-capture microdissection (LCM) and spatial transcriptomics, but these methods carry inherent limitations. LCM has been utilized to isolate amyloid-β plaques and NFTs, and would theoretically allow the comparative analysis of NFT-bearing and NFT-free cell populations [9]. However, LCM requires the manual selection of cells, affecting throughput and introducing potential sampling bias [8, 10, 37]. LCM also introduces artificial boundaries, both from laser dissection (x and y coordinates) and from tissue slide sectioning (z coordinates), such that single cells may be fractured and multiple cells may be merged in the same dissected area. Spatial transcriptomic and proteomic technologies have also been leveraged to comparatively profile NFT-adjacent regions [7, 39], but these carry limitations in both resolution and applicability to genomic and epigenomic interrogation. Spatial methods also do not permit physical enrichment or selection of specific cells. This limitation is especially relevant for rare cellular populations, such as specific subtypes or pathological states.

Fluorescence-activated cell sorting (FACS) employs high-throughput physical separation of individual cells, enabling a breadth of downstream analyses, including genomic studies. However, traditional FACS is limited for archival frozen human brain tissue. Based on the localization of NFTs to the cytoplasmic compartment, Otero-Garcia and colleagues developed a FACS-based method to isolate intact somas, which contain nuclei, cytoplasm, and cell membrane components that remain after axon and dendrite shearing during homogenization [29]. While this enabled the separation of somas with NFTs, isolation schemes based on nuclei have several potential advantages over soma isolation [1, 13, 18, 29]. Nuclear isolation schemes can have fewer experimental steps, shorter durations, and better-defined products than available whole-soma preps, preserving tissue and nucleic acid integrity [13]. Single-nucleus RNA sequencing (snRNAseq) methodology, in comparison to single-cell RNA sequencing (scRNAseq), may also improve discovery of certain rare cell types [43] and is less subject to cell-type-dependent bias and cell-isolation-based transcriptional artifacts [1]. Finally, isolating nuclei may carry advantages for genomic and epigenomic studies, including profiling nucleus-specific regulatory mechanisms [13] as well as technical compatibility with accessible chromatin profiling [5, 27]. Although the cytoplasmic location of tau aggregates would suggest incompatibility with nuclear isolation [29], pathological tau reportedly interacts with the nuclear pore complex [11], which may cause tau to adhere to the nucleus and thus potentially enable the profiling of isolated nuclei based on cytoplasmic NFT formation.

Here we describe a method for the isolation of single intact neuronal nuclei from human brain tissue based on the tau aggregation that occurred in a given cell. Using a rapid method for nuclear isolation and immunolabeling of tau, we employed FANS to separate a population of neuronal nuclei that carry tau aggregates and thus appear to represent NFT-bearing neurons in AD, which we refer to as tau+ nuclei (**Figure 1**). We then visualized FANS-sorted nuclei with confocal microscopy to verify the localization of tau signal, and employed mixed-sample preparation with genotyping to confirm cellular specificity. This method allows for the interrogation of human neuronal nuclei on the basis of single-cell tau pathology, designed to enable a diverse array of rapid-preparation genomic studies, including single-nucleus genomics, transcriptomics, and epigenomics to dissect the molecular signatures of neurodegeneration.

**Fig. 1.**
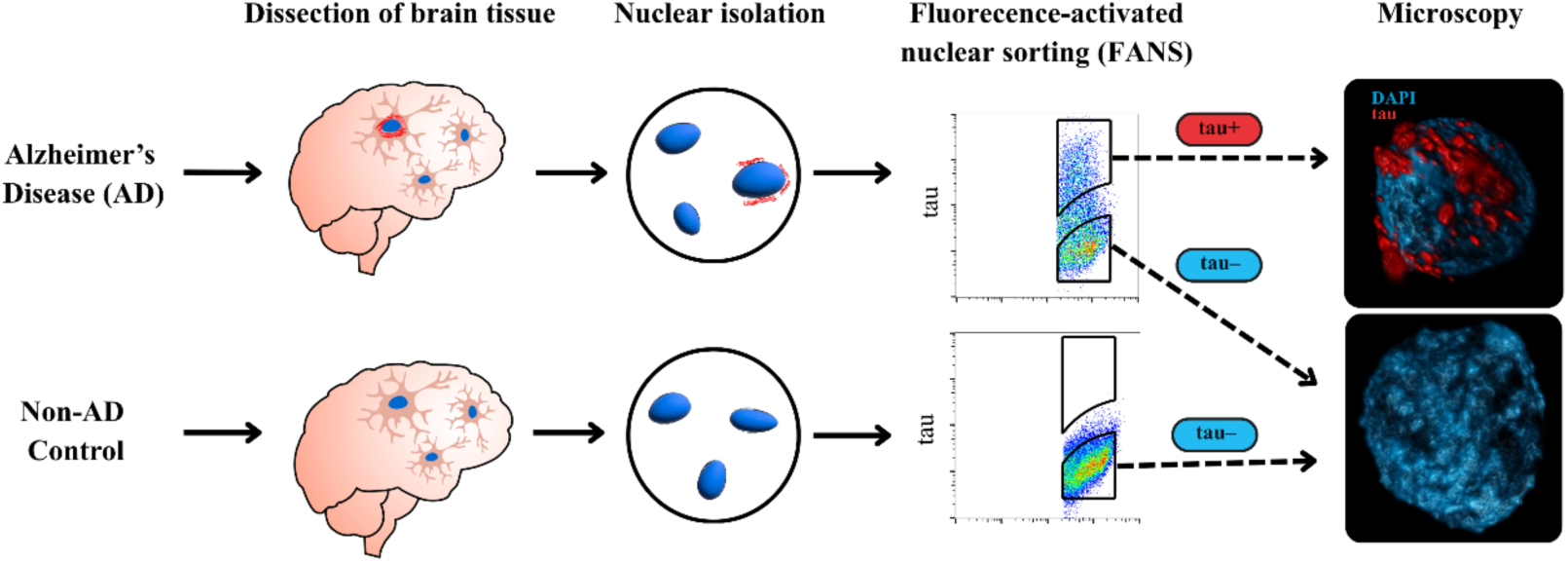
Experimental schematic. Experimental outline for tau-based nuclear sorting and microscopy. From frozen human postmortem brain tissue, neuronal nuclei were isolated, sorted for adherent tau signal by fluorescence-activated nuclear sorting (FANS), and imaged by confocal microscopy.

## Materials and Methods

### Human tissue samples and selection of cases

Post-mortem frozen human tissues were obtained from the Massachusetts Alzheimer’s Disease Research Center at Massachusetts General Hospital, the Brigham and Women’s Hospital Neuropathology Tissue Repository and Clinical Data Bank, the NIH Neurobiobank (including sites of the University of Maryland Brain and Tissue Bank and Mount Sinai Brain Bank), and the Mayo Clinic Brain Bank. Research on these de-identified specimens was approved by the Mass General Brigham Institutional Review Board (protocol 2019P003790). AD cases had a clinical history consistent with AD, pathologically confirmed Alzheimer’s disease neuropathologic change (ADNC), and no other substantial neurodegenerative pathology. ADNC was confirmed using IHC for phospho-tau (epitope Ser202, Thr205) using a monoclonal antibody (AT8) (ThermoFisher, Waltham, MA, Cat# MN1020, 1:5000) and for Aβ (DAKO, Santa Clara, CA. 6F/3D, 1:600). NFT density in tissue was determined by semi-quantitative evaluation of tau IHC on formalin-fixed paraffin-embedded tissue from the prefrontal cortex, where cases were assigned a density score of 0-3 (0 none, 1 sparse, 2 moderate, 3 numerous/frequent). Non-AD control cases had no clinical history of dementia or other neurological disease, but were examined neuropathologically with Braak staging and prefrontal NFT density documented here when available. Case information is reported in **Table S1**. Studies were performed on prefrontal cortex, identified as Brodmann areas 9/46 or middle frontal gyrus.

### Isolation of single nuclei for FANS

Nuclear isolation was performed on freshly frozen postmortem brain tissue, using an established sucrose-cushion method [25], as follows. Prefrontal cortex brain tissue, stored at – 80° C, was dissected and Dounce homogenized on ice (∼30 grinder strokes) in chilled lysis buffer (0.32 M sucrose, 5 mM CaCl_2_, 3 mM MgAc_2_, 0.1 mM EDTA, 10 mM Tris-HCl, 0.1% Triton X-100, 1 mM DTT, pH 8.0). Tissue homogenates were layered on top of a sucrose cushion (1.8 M sucrose, 3 mM MgAc_2_, 10 mM Tris-HCl, 1 mM DTT, pH 8) and centrifuged for 30 min. at 30,000 × *g* and 4° C. Following centrifugation, nuclear pellets were submerged in ice-cold immunostaining buffer (PBS pH 7.4, with 1% bovine serum albumin) and allowed to equilibrate for 10 min. Nuclear pellets were then resuspended, filtered, and stained with 4′,6-diamidino-2-phenylindole (DAPI, 1:1000), anti-NeuN antibody conjugated directly to Alexa Fluor 488 (NeuN-AF488, Millipore MAB377X, clone A60, 1:1250), and an anti-tau antibody. Tau antibodies included Tau-phospho-Ser404 (Cell Signaling, #98523, D2Z4G, 1:250), Tau-phospho-Thr205 (Cell Signaling, #53001, E7D3E, 1:250), Tau-phospho-Ser262 (BioLegend, #849501, A15091A, 1:1000), and Tau mAb HT7 (Invitrogen, #51-5916-42, eBioscience, 1:250). Tau(P-Ser404), tau(P-Thr205), and tau (HT7) were conjugated directly to Alexa Fluor 647, while tau(P-Ser262) was detected by secondary antibody, goat anti-mouse, conjugated to AF555, and evaluated on the phycoerythrin (PE) channel when no specific AF555 channel is was available. Unspecified references to a tau antibody, such as tau-AF647, correspond to tau(P-Ser404). Nuclei were incubated in an antibody cocktail at 4° C with gentle rotational inversion for 15 min. Stained nuclei were washed (5 min. centrifugation at 500 × *g* and 4° C, with subsequent resuspension in immunostaining buffer). For tau(P-Ser262), secondary antibody staining was incubated for 30 min. at 4° C. A subset of samples was also tested with a different nuclear isolation method requiring neither sucrose nor iodixanol (OptiPrep) centrifugation, from the Allen Brain Institute [1], which showed similar results.

### Soma preparation for isolation of human brains cells and comparison to nuclear preparation

Single soma were prepared from freshly frozen postmortem human brain tissue using a protocol adapted from the lab of Dr. Inma Cobos [29]. Tissue pieces (20-50 mg) were dissected and homogenized on ice, using Potter-Elvehjem homogenizers and ∼15 strokes. Tissue was homogenized in 3.5 mL of cold lysis buffer (0.25 M sucrose, 25 mM KCl, 5 mM MgCl_2_, 10 mM Tris-HCl pH 8, 1 μM DTT). Homogenates were then filtered through 100 μm strainers and centrifuged for 5 min. at 500 × g in a pre-cooled swinging-bucket centrifuge (4°C). Subsequent pellets were then resuspended in a 21% iodixanol solution (0.075 M sucrose, 5 mM MgCl_2_, 25 mM KCl, 10 mM Tris-HCl pH8, 42% OptiPrep (60% w/v)) and layered on top of a 25% iodixanol buffer (0.146 M sucrose, 10 mM MgCl_2_, 48 mM KCl, 19 mM Tris-HCl pH8, 25% OptiPrep (60% w/v)). Samples were then centrifuged for 20 min. at 17,000 × g at 4 °C. Subsequent pellets were resuspended in a separate tube in a blocking buffer (2% BSA in PBS). Soma were blocked for 15 min., then centrifuged for 5 min. at 500 × g at 4 °C. They were then resuspended in 1 mL of an immunostaining buffer (0.5% BSA in PBS) and stained utilizing the same antibody cocktail applied to isolated nuclei. For staining, soma were incubated at 4 °C with gentle rotation for 40 min., then centrifuged for 5 min. at 500 × g at 4 °C. Of note, the 15-min. blocking and 40-min. immunostaining conditions were implemented following personal communication with Dr. Cobos, and differ slightly from the originally published protocol, which had no blocking step and a 40-min. incubation [29]. Following staining, pellets were resuspended in 1 mL of immunostaining buffer.

### Separation of tau+ nuclei by fluorescence-activated nuclear sorting (FANS)

FANS was used to distinguish and sort nuclei with tau immunofluorescent signal. FANS was performed primarily using a BD FACS Aria II (software BD FACSDiva v8.0.2/v8.0.3), with a subset of experiments performed on a BD Biosciences LSRFortessa flow analyzer, data gathered with BD FACSDiva (v9.7) and analyzed with FlowJo (v10.4) software. PBS was used as sheath fluid with a sheath pressure of 20 psi and a 100-μm nozzle. Tau+ nuclei were identified by a progression of gates drawn around target populations in the following plots (shown in Figure 2): forward scatter area (FSC-A) vs. side scatter area (SSC-A), FSC-A vs. forward scatter height (FSC-H), FSC-A vs. DAPI, FSC-A vs. NeuN-AF488, and NeuN-AF488 vs. tau-AF647. Forward scatter and side scatter plots were used to distinguish single nuclei from debris (no intact nuclei) and doublets (multiple nuclei in the same droplet). DAPI was used to identify diploid (2n) nuclei and assist in removal of doublets. NeuN-AF488 staining produced a bimodal signal distribution distinguishing between NeuN− (non-neuronal) and NeuN+ (neuronal) nuclei.

**Fig. 2.**
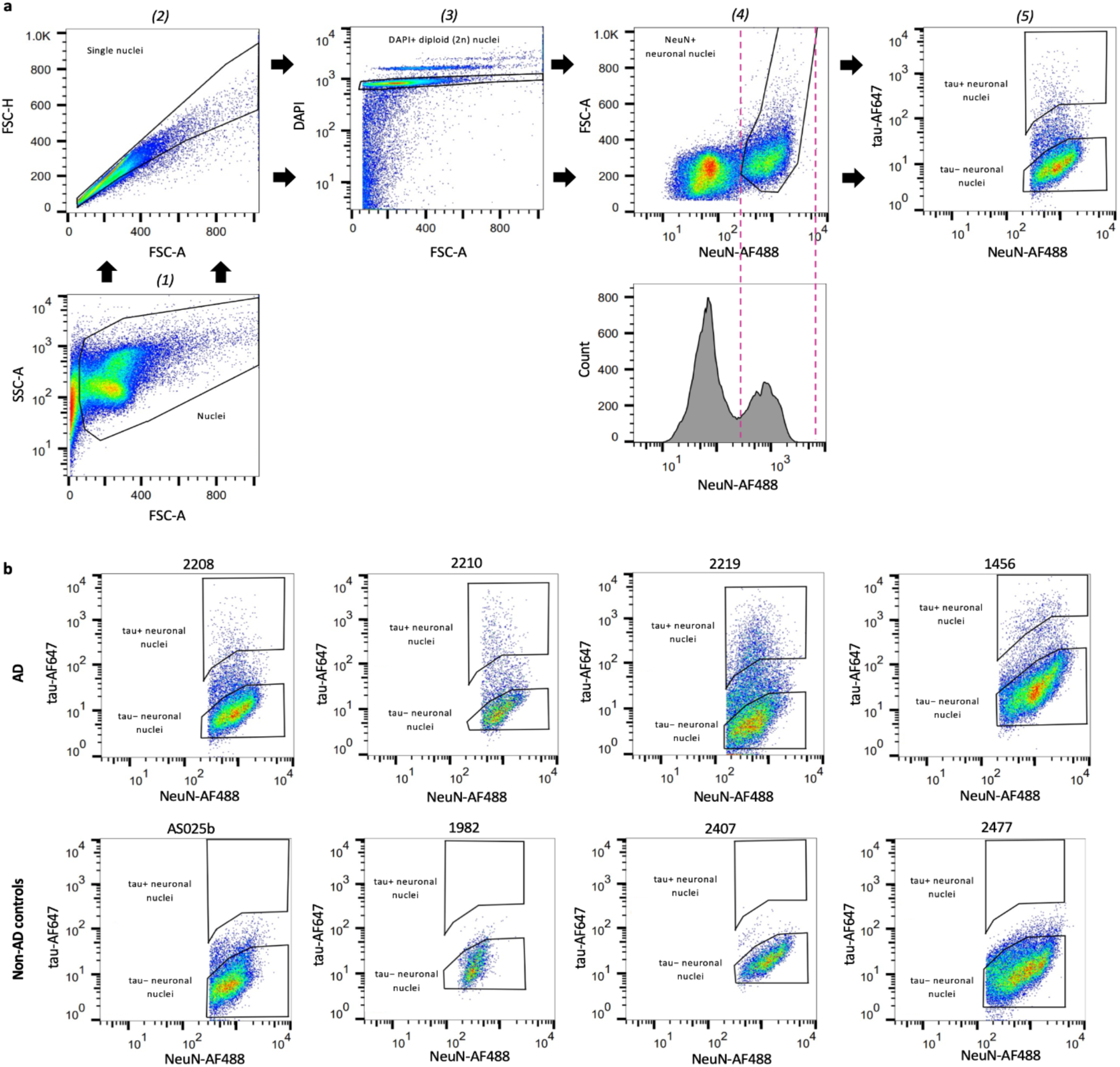
Fluorescence-activated nuclear sorting (FANS) isolation of single nuclei by pathological tau status. **(a)** Full FANS gating strategy to isolate neuronal nuclei from frozen postmortem AD brain by pathological tau status with tau (phospho-Ser404)-AF647. (1), FANS plot of side scatter area (SSC-A) vs. forward scatter area (FSC-A), used to separate nuclei from debris. (2), FANS plot of forward scatter height (FSC-H) vs. forward scatter area (FSC-A), used to separate single nuclei from doublets. The full population of nuclei as gated in (1) is shown. (3), FANS plot of DAPI vs. forward scatter area (FSC-A), used to isolate DAPI+ diploid cellular nuclei. The full population of single nuclei as gated in (2) is shown. (4), FANS plot of forward scatter area (FSC-A) (upper) vs. NeuN-AF488, used to separate NeuN+ neuronal nuclei from glia and other cell types. A NeuN count plot (lower) was used in conjunction with the above plot to help visualize the bimodal distribution of NeuN staining. The full population of DAPI+ diploid cellular nuclei as gated in (3) is shown. (5), FANS plot of tau(P-S404)-AF647 vs. NeuN-AF488 used to separate tau+ neuronal nuclei from tau– neuronal nuclei. The full population of NeuN+ neuronal nuclei as gated in (4) is shown. **(b)** Representative FANS plots of NeuN+ neuronal nuclei from four AD (top) and four non-AD control (bottom) brains. FANS plots of tau(P-S404)-AF647 vs. NeuN-AF488 are used to separate tau+ neuronal nuclei from tau− neuronal nuclei. The full population of NeuN+ neuronal nuclei is shown for each case.

Tau-AF647 staining of neuronal nuclei from AD produced a distinct cluster of tau− nuclei with a scattering of high staining nuclei designated as tau+. Our standard approach to identifying tau+ AD neurons was to examine a non-AD control sample in parallel, informing the drawing of tau+ gates in the AD sample, based on the patterns evident in **Figure 2**. For comparisons across multiple experiments, or in settings where a parallel non-disease control sample is not available, we utilized a gate-drawing approach in which the height of the lower boundary of the tau+ gate was determined by standardizing it to the ratio between the tau− population spread and the intermediate signal spread in a non-disease control case **(Figure S4)**.

### Confocal microscopy of FANS-sorted nuclei

For microscopy, tau+ and tau− nuclei were sorted by FANS into 4% paraformaldehyde (PFA) (500 – 1,000 nuclei per microscopy experiment). PFA nuclear suspensions were mixed 1:1 with Vibrance™ Antifade Mounting Medium (Vectashield), and 5 uL of the resultant mixture was transferred to Superfrost Plus Slides (Fisher) before mounting with coverslips for optical visualization. Random nuclei from each case and sorting condition were imaged with a Zeiss LSM (980) confocal microscope equipped with an Airyscan-2 super-resolution module. The Plan-Apochromat 63x/1.40 Oil DIC M27 objective was used for imaging. Images were captured at 16-bit depth at 1248 × 1248 resolution using default Airyscan-2 super-resolution mode at 4× digital magnification. Z-stack slices were captured every 148.5 nm. 405 (DAPI channel), 488 (NeuN immunostaining), and 639 (tau immunostaining) nm lasers were used for acquisition. All acquisition parameters were held constant across different samples. Airyscan-2 super-resolution processing and 3D surface projection were performed using Zeiss ZEN Blue software. Z-stacks were analyzed using FIJI ImageJ with consistent brightness settings applied to accurately depict fluorescence intensity.

### Single-cell whole-genome amplification by primary template-directed amplification (PTA)

PTA was performed (1) to compare the suitability of nuclear and soma preparations for single-cell genome studies and (2) as one subcomponent of the human-human mixing experiment with exome genotyping readout. PTA was performed as previously described [23] using ResolveDNA Whole Genome Amplification Kits (v1, BioSkryb, Durham, NC), following manufacturer protocol. Briefly, single nuclei or soma were sorted into 96-well plates containing cell buffer, then lysed for 10 min. on ice using an alkaline lysis buffer. The sample was then neutralized and reaction mix was added. Amplification was then performed at 30 °C, followed by a brief incubation at 65 °C to inactivate enzymes. Amplified DNA underwent bead purification using Ampure XP (Beckman Coulter, Brea, California) beads. 40 μL 1X Ampure XP beads were added to 20 μL amplified DNA reaction volume and incubated for 10 min., after which supernatant was removed from the beads using a magnetic plate (BioSkryb, Durham, NC). Beads were then washed with 80% fresh ethanol twice and air-dried, after which they were resuspended in 40 μL low-TE elution buffer (10 mM Tris-HCl pH 8, 0.1 mM EDTA). 38 μL of purified DNA in low-TE buffer were removed from the beads using a magnetic plate. Yield and fragment size analyses were performed using the High Sensitivity D5000 Screen Tape Assay on TapeStation 4200 (Agilent Technologies, Santa Clara, California).

### Mixing experiments to confirm tau biological origin: human-human mixing experiment with exome genotyping readout

Prefrontal cortex tissues from one AD and one non-AD control brain were dissected and placed together for Dounce homogenization, followed by nuclear isolation. The mixed nuclear suspension was sorted by FANS. 500 tau+ and 500 DAPI+ nuclei were collected separately, and subjected to PTA whole-genome amplification, using the Bioskryb ResolveDNA Whole Genome Amplification Kit in the same manner as we previously reported for single neurons [23]. The PTA-amplified genomic material was subjected to bulk whole-exome capture (Agilent SureSelectXT Human All Exon V7) and sequencing (Illumina NovaSeq6000 S4, performed by Psomagen). Raw reads were aligned to the GRCh37 human reference genome by BWA-MEM [20], and processed by Picard and GATK [24] for duplicate removal, base quality recalibration, and indel realignment. Reads with four or more mismatches and sites with 150X or less depth were excluded. Single-nucleotide polymorphisms (SNPs) specific to each brain were determined by using previously generated bulk tissue genome sequencing data [25], and only common dbSNP sites that are heterozygous genotype in one sample and reference-homozygous in the other sample were considered. The variant allele fractions (VAFs) of those SNPs were characterized and assessed for each pool of nuclei.

### Mixing experiments to confirm tau biological origin: human-mouse mixing experiment with single-cell RNA sequencing species read mapping readout

Tissues from one human AD prefrontal cortex and one non-AD mouse brain were mixed, combining both in the same Dounce homogenization procedure, followed by nuclear isolation. The mixed nuclear suspension was sorted using FANS. 7000 tau+ nuclei and 7000 DAPI+ nuclei were sorted into separate wells of a 96-well plate, then subjected to snRNAseq using the 10X Genomics Next GEM Single Cell 3’ GEM Kit v3.1 and Chromium Controller. Libraries were prepared using the 10X Genomics Dual Index Plate. Each library was sequenced and the origin of the nuclei was determined by assessing the species-specificity of transcripts from each nucleus. The relative abundance of human (AD) nuclei to mouse (non-AD) nuclei was assessed in each sorted population, with the DAPI+ population representing the input mixed nuclear population abundance, while the tau+ population was assessed for enrichment in human transcripts corresponding to AD cells indicating tau from the original cell carrying a tau aggregate.

### Mixing experiments to confirm tau biological origin: statistical analysis of mixing experiments

Mixing experiments were analyzed using *χ*^2^ test statistics. The false positive rate (FPR), false discovery rate (FDR), and enrichment score were calculated to quantitatively evaluate the performance of tau-based nuclear sorting. FPR reflects the probability of a nucleus from an aggregate-free cell being sorted as tau+. The FDR reflects the proportion of aggregate-free nuclei in the sorted tau+ population. The enrichment score reflects the enrichment of tau-aggregate-bearing nuclei in the sorted tau+ population.

For the human-human mixing experiment, the false positive rate *p* was calculated using the median variant allele fractions from each sorted group. For input DAPI+ nuclei, the median VAF from non-AD control brain was 0.212 and median VAF from AD brain was 0.247. In tau+ sorted nuclei, the median VAF from non-AD control brain was 0.0123 and the median VAF from AD brain was 0.457.

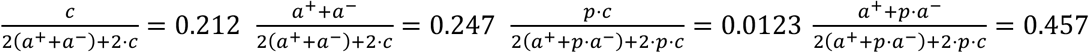

From the measured VAFs, the above equations were used to calculate population abundances, where *c* represents the initial number of nuclei from non-AD control brain, *a*^+^ represents the initial number of tau+ nuclei from AD brain, and a^−^ represents the initial number of tau− nuclei from AD brain (**Figure S3**). Of note, here *a*^−^ includes the theoretical remaining population of nuclei not included in the tau+ gate, since no tau− population was directly targeted in this experiment. Based on the proportion of tau+ nuclei in AD (8.46% in this case), we calculated the false positive rate *p* to be 0.266%.

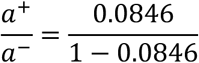

For the human-mouse mixing experiment, the false positive rate *p* was calculated similarly using the number of nuclei mapped to mouse or human from the input DAPI+ nuclei (1059 mouse, 431 human) and from the tau+ sorted nuclei (116 mouse, 1803 human).

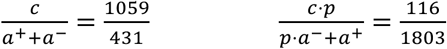

The above equations were used where c represents the initial number of nuclei from mouse control brain, *a*^+^ represents the initial number of tau+ nuclei from AD brain, and *a*^−^ represents the initial number of tau− nuclei from AD brain (**Figure S3**). Using a ratio of *a*^+^/*a*^−^ based on the proportion of tau+ nuclei (8.46% in this case), we calculated the false positive rate *p* to be 0.227%.

For both mixing experiments, we used the FPR to calculate the FDR. The FDR, which is the proportion of tau− nuclei in the tau-sorted population, is influenced by the ratio of non-AD control neuronal nuclei (human or mouse) to AD neuronal nuclei. For both mixing experiments, we calculated FDR *q* based on the nuclei sorted from the human AD brain tissue.

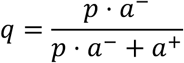

For both mixing experiments, we calculated the enrichment score (*E*) as the ratio of AD tau+ nuclei to non-AD control nuclei (human or mouse) before and after tau sorting. We again used the DAPI-sorted nuclei to represent the mixed nuclear population without any enrichment based on tau-specific signal.

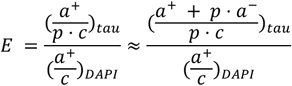

## Results

### Separation of single AD nuclei by single-cell tau pathology

Genomic and transcriptomic profiling of single nuclei can provide detailed information about cellular heterogeneity and function [1, 13, 14, 18, 25], though previous studies have appropriately raised the conceptual implausibility of studying dissociated nuclei based on a cytoplasmic constituent such as tau [29]. Based on reports that tau may be present in or on cellular nuclei [11, 22], we hypothesized that tau may adhere to purified nuclei, thus enabling the identification and isolation of nuclei from neurons with tau aggregation from the brain in AD.

To examine tau in populations of neuronal nuclei, we prepared nuclei from the prefrontal cortex of postmortem human brain. To identify and separate specific populations, we stained the isolated nuclei for DAPI to label DNA, an antibody against the pan-neuronal marker NeuN, and an antibody against tau. We then isolated tau+ neuronal nuclei by FANS using a progression of gates drawn around target populations (**Figure 2a**). In the NeuN+ population, examined as we have reported previously [25], we observed a tight cluster of tau− nuclei along with a spread of nuclei with higher tau signal (**Figure 2a**, plot 5), resembling previously reported soma populations identified as tangle-bearing neurons [29]. We drew a relatively conservative gate around the neurons with the highest tau signal and designated this population as tau+ (**Figure 2**). In our studies of tau− and tau+ neurons, we have typically employed this conservative gating strategy, excluding an intermediate signal population to ensure high confidence in the tau+ and tau− populations for downstream studies (**Figure 2**).

### Tau+ nuclei are enriched in individuals with Alzheimer’s disease tau pathology

We next examined the specificity of tau+ neuronal nuclei for AD by applying the tau nuclear sorting method to multiple AD and non-AD control samples. Here, we profiled four advanced AD (tau Braak stage V-VI) cases and four aged non-AD controls (**Table S1**), with nuclear isolation performed in parallel during the same experiment. We found that each AD case showed a distinct population of tau+ nuclei, in contrast to non-AD controls, which showed minimal to no tau+ nuclei (**Figure 2b**). These findings indicate the presence of a substantial disease-related tau+ neuronal nuclear population.

Based on the reported hyperphosphorylated state of misfolded aggregated tau [40], our initial strategy was to develop this FANS method using a phospho-specific antibody directed at a phosphorylated tau epitope, serine 404 (tau-P-S404). However, we also observed similar separation of nuclei with three other anti-tau antibodies: tau(P-T205) and tau(P-S262), which are directed against other tau phospho-epitopes, and tau(HT7), a “total tau” antibody which recognizes tau species without requirement of phosphorylation (**Figure S1**). All anti-tau antibodies showed a similar pattern on FANS as tau(P-S404), with a tightly clustered population of tau− nuclei and a subpopulation with higher tau+ signal in AD that is not observed in non-AD controls. Interestingly, the HT7 total-tau antibody also resolved a population of neuronal nuclei with elevated tau signal in AD but not in controls, as with the P-tau antibodies, suggesting that this signal does not depend on hyperphosphorylation alone and may more broadly reflect tau aggregates that have adhered to the nucleus.

### Sorted tau+ nuclei show adherent extranuclear tau

To better understand the morphology and localization of tau in isolated nuclei, we performed confocal microscopy with Airyscan super-resolution processing on populations of neuronal nuclei after tau-based FANS. We examined representative tau+ and tau− sorted nuclei from AD, along with nuclei from non-AD controls (**Figure 3**). In tau+ sorted nuclei from AD brain, we observed various levels of tau adherent to the surface of the nuclei (**Figure 3a**). Sorted tau− nuclei from AD (**Figure 3b**) and nuclei from non-AD controls (**Figure 3c**) did not show appreciable tau signal.

**Fig. 3.**
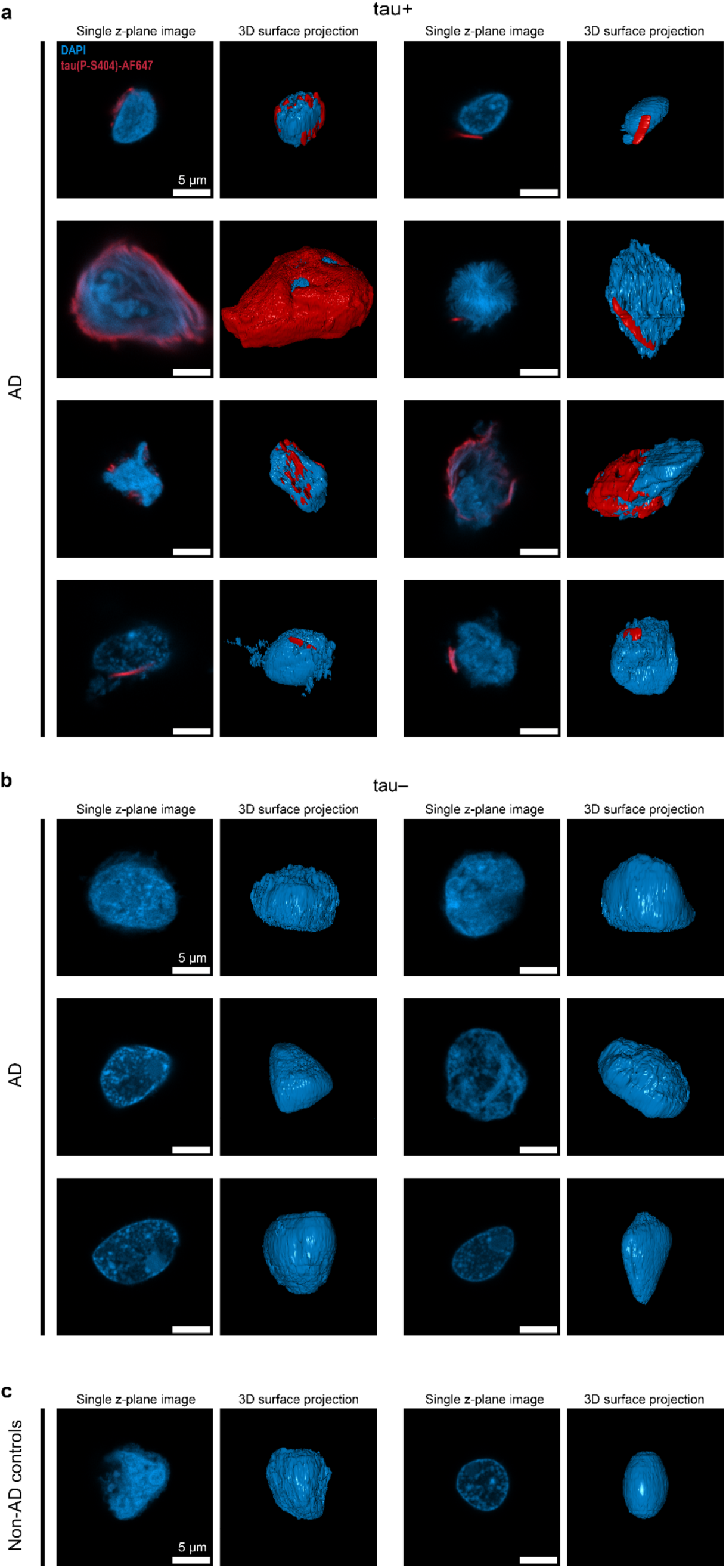
Confocal microscopy z-plane images and 3D surface projections of tau-FANS-sorted single neuronal nuclei. Following flow sorting, nuclei were fixed and imaged by confocal microscopy with Airyscan super resolution processing. Each nucleus is shown by a single thin z-plane slice from the center of the nucleus and also by a 3D surface projection from the entire stack of z-plane images. Nuclei are labeled for DAPI (blue) and for tau(P-S404)-AF647 (red). Scale bar = 5 μm. **(a)** Tau+ neuronal nuclei from AD brain. **(b)** Tau− neuronal nuclei from AD brain. **(c)** Neuronal nuclei from non-AD control brain.

Our microscopic examination of sorted tau+ nuclei showed the tau localized to the outside of the nucleus, where it may be adherent to the nuclear envelope. We did not observe tau signal within nuclei, which is notable in the context of published reports that tau can be found in the nucleus under some conditions [4, 22]. However, our observation here with an antibody to the specific phosphoepitope tau(P-S404) would not preclude the presence of unphosphorylated or hypophosphorylated intranuclear tau, which has been reported [22], or tau phosphorylated at other epitopes not recognized by this phospho-tau antibody.

The extranuclear location of the tau on isolated nuclei, visualized in **Figure 3a**, suggests that we are observing cytoplasmic tau which remained on the nucleus through the tissue homogenization, nuclear isolation, and FANS procedures. Indeed, it has been reported that cytoplasmic tau can adhere to the nuclear pore complex [11], providing a potential explanation by which tau aggregates remained with the nucleus during isolation.

The specificity of tau+ nuclei in AD versus controls, tau+ extranuclear localization, and aggregate nature of tau+ forms together suggest that the tau detected on FANS and visualized by microscopy originated in neurons with cellular aggregates of tau prior to nuclear isolation.

The tau adherent to nuclei shows variation in its quantity and morphologic patterns, as captured by the representative images displayed in **Figure 3a**. Some nuclei are entirely encased in tau, some show multiple non-contiguous clumps of tau, and others have small extranuclear tau deposits. Histologically, NFT-bearing neurons appear more uniform with tau broadly distributed in the cytoplasmic compartment. The variation in extranuclear tau that we observe in isolated nuclei appears to reflect the range of tau signal captured during flow sorting, which could be impacted by changes that occur during tissue homogenization or nuclear isolation, during which NFTs may collapse or condense against the nucleus, or portions may become detached and lost.

### Tau+ nuclei reflect a cell’s native tau accumulation

Our FANS and microscopy results suggest that the tau signal on the surface of isolated nuclei originated in NFT-bearing neurons. However, given the localization of the tau on the outside of the isolated nuclei, we considered the possibility that tau dissociated from NFT-bearing cells and adhered to other unrelated nuclei during processing. To confirm the specificity of the tau signal for the nucleus of the original NFT-bearing neuron, we performed two separate experiments mixing tissue from AD brain with tissues lacking significant tau tangles. In each experiment, we combined the two brain samples at the beginning of the experiment, then performed homogenization and nuclear isolation on the tissue mixture and sorted separate pools of tau+ and DAPI+ neuronal nuclei **(Figure 4)**. If tau detected with nuclei reflects tau from the original cell, we expected to observe enrichment of neuronal nuclei from the AD brain in the tau+ population relative to the input (DAPI+) population of nuclei.

**Fig. 4.**
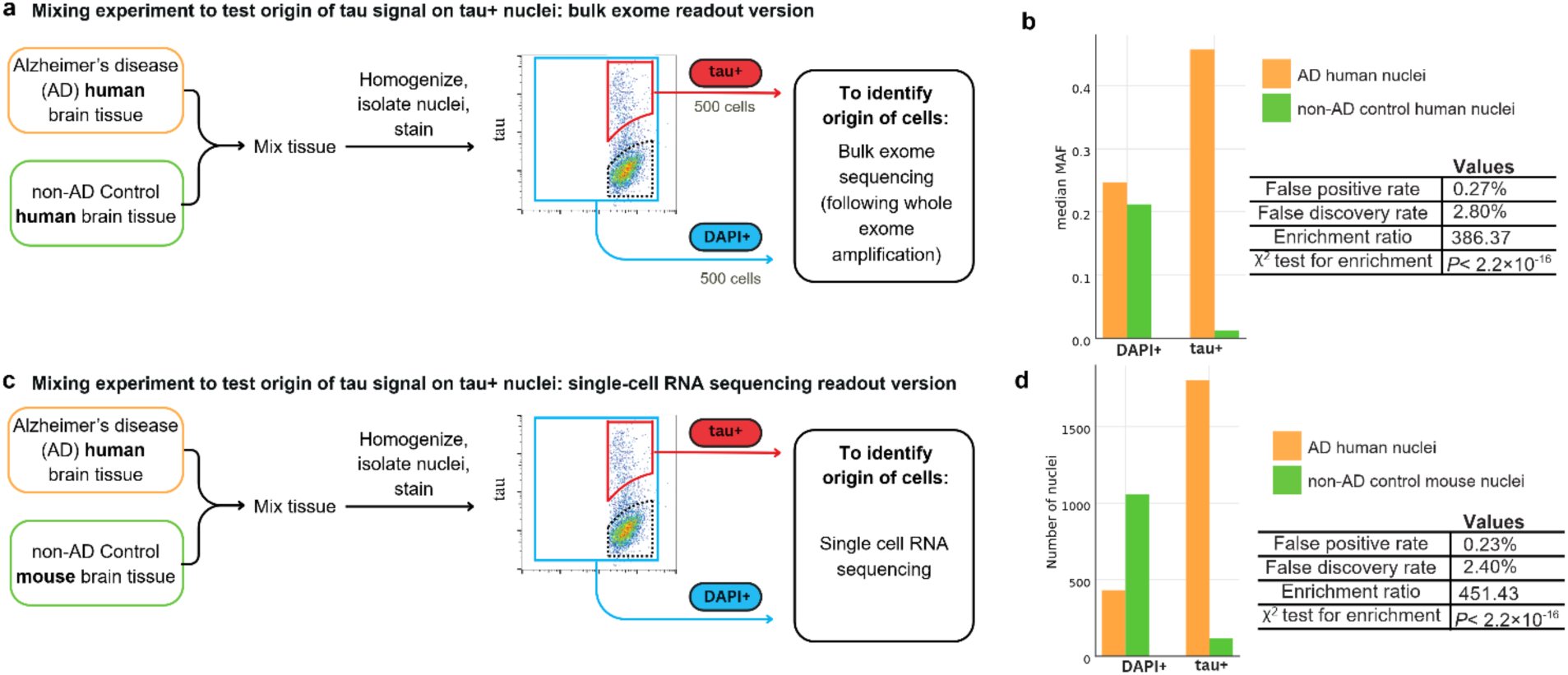
Mixing experiments to confirm biological cell origin of tau+ signal on single neuronal nuclei. (**a-b**) Human-human bulk exome version. **(c-d)** Human-mouse single-nucleus RNA sequencing (snRNAseq) version. **(a)** Experimental outline for the bulk exome version of the mixing experiment. Frozen postmortem tissue from AD brain was mixed with frozen postmortem tissue from non-AD control brain. Samples were homogenized together, and nuclei were isolated and sorted according to tau status by FANS. 500 DAPI+ (input population) and 500 tau+ neuronal nuclei were studied as two separate pools. DAPI+ and tau+ sorted neuronal nuclei were subjected to bulk whole exome sequencing. **(b)** The variant allele fraction of SNPs specific to the AD sample and SNPs specific to the non-AD control sample were determined for tau+ and DAPI+ populations. tau+ nuclei show substantial enrichment in SNPs from the AD sample and are markedly depleted in SNPs from the non-AD control sample. False positive rate, false discovery rate, and enrichment ratio are reported in the table below. **(c)** Experimental outline for the snRNAseq version of the mixing experiment. Frozen postmortem tissue from AD brain was mixed with frozen non-AD mouse tissue. Samples were homogenized together, and nuclei were isolated and sorted according to tau status by FANS. Several thousand DAPI+ (input population) and tau+ neuronal nuclei were studied as two separate pools. DAPI+ and tau+ sorted neuronal nuclei were subjected to snRNAseq. **(d)** The number of nuclei reported to originate from human AD tissue and mouse non-AD tissue was determined for DAPI+ and tau+ populations. Tau+ nuclei show substantial enrichment in SNPs from the AD sample and are markedly depleted in SNPs from the non-AD control sample. False positive rate, false discovery rate, and enrichment ratio are reported in the table below.

In the first experiment, we mixed two human tissues, from AD and non-AD control brain, and sorted separate pools of 500 tau+ and 500 DAPI+ neuronal nuclei **(Figure 4a)**. To assess the origin of the nuclei in each group, we performed whole-genome amplification followed by whole-exome sequencing. For each population, we determined the variant allele fraction of heterozygous single-nucleotide polymorphisms (SNPs) specific to the AD sample and heterozygous SNPs specific to non-AD control (**Figure S2**), finding 386-fold enrichment of nuclei from AD brain in the tau+ group (median VAF: 0.467) relative to the DAPI+ group (median VAF: 0.247) and corresponding marked depletion of nuclei from non-AD control brain in the tau+ group (median VAF: 0.012) relative to the DAPI+ group (P < 2.2 × 10^-16^, χ^2^ test) (median VAF: 0.212) **(Figure 4b)**. This bulk experiment demonstrates strong enrichment of AD tissue in the tau+ sorted group relative to the full DAPI+ population based on variant allele fraction; however, we also wanted to leverage a single-cell approach to confirm this observation at the level of individual cells.

In the second experiment, we mixed tissue from human AD brain with non-AD mouse brain for ease of genetic distinction, then performed homogenization and nuclear isolation (**Figure 4c**). From the mixed nuclear suspension, using FANS, we sorted several thousand tau+ and DAPI+ neuronal nuclei. To assess the origin of the nuclei in each group, we performed single-nucleus RNA sequencing followed by transcript species matching to determine the origin of each nucleus. For each population, we determined the number of mouse and human nuclei in each sorted population, finding 451-fold enrichment of nuclei from AD brain in the tau+ group relative to the DAPI+ group (P < 2.2 × 10^-16^, χ^2^ test) **(Figure 4d)**.

After statistical analysis (see Materials and Methods), both experiments show comparable false discovery rates (2.80% and 2.40%, respectively), false positive rates (0.27% and 0.23%, respectively), and enrichment ratios (386 and 451, respectively). The high enrichment ratios and low false positive rates agreed upon by both experiments suggest that the tau signal detected by FANS and visualized by microscopy retains a high degree of originating source specificity and represents biologically relevant disease-associated tau.

### Tau signal on isolated nuclei corresponds to aggregate-bearing neurons

As our findings indicate that isolated tau+ nuclei are highly specific for neurons that carried native tau aggregates, we next examined the detection capability of tau+ nuclei for capturing neurons bearing aggregates. We reasoned that nuclear isolation may incur some loss of tau aggregates from the native state, producing some false tau− nuclei. We therefore performed a series of experiments (**Figure 5a-d**) to compare tau sorting of nuclei with soma, a previously published preparation method for tau tangle-bearing neurons, which may be considered the current gold standard for isolation of tangle-bearing neurons [29]. First, we quantified the proportion of neurons that bore tau aggregates, in triplicate experiments across two AD cases (**Figure 5a**). We found that nuclear and soma preparations produce highly similar yields of sorted tau+ neurons, with no significant difference observed (*P =* 0.39, 0.97, in respective AD cases, Welch’s *t*-test). Therefore, while nuclei may lose some cytoplasmic tau aggregates during preparation, as suggested by some of our microscopy findings from **Figure 3a**, nuclei appear to retain sufficient tau aggregate signal to perform comparably to soma in classification as tau+.

**Fig. 5.**
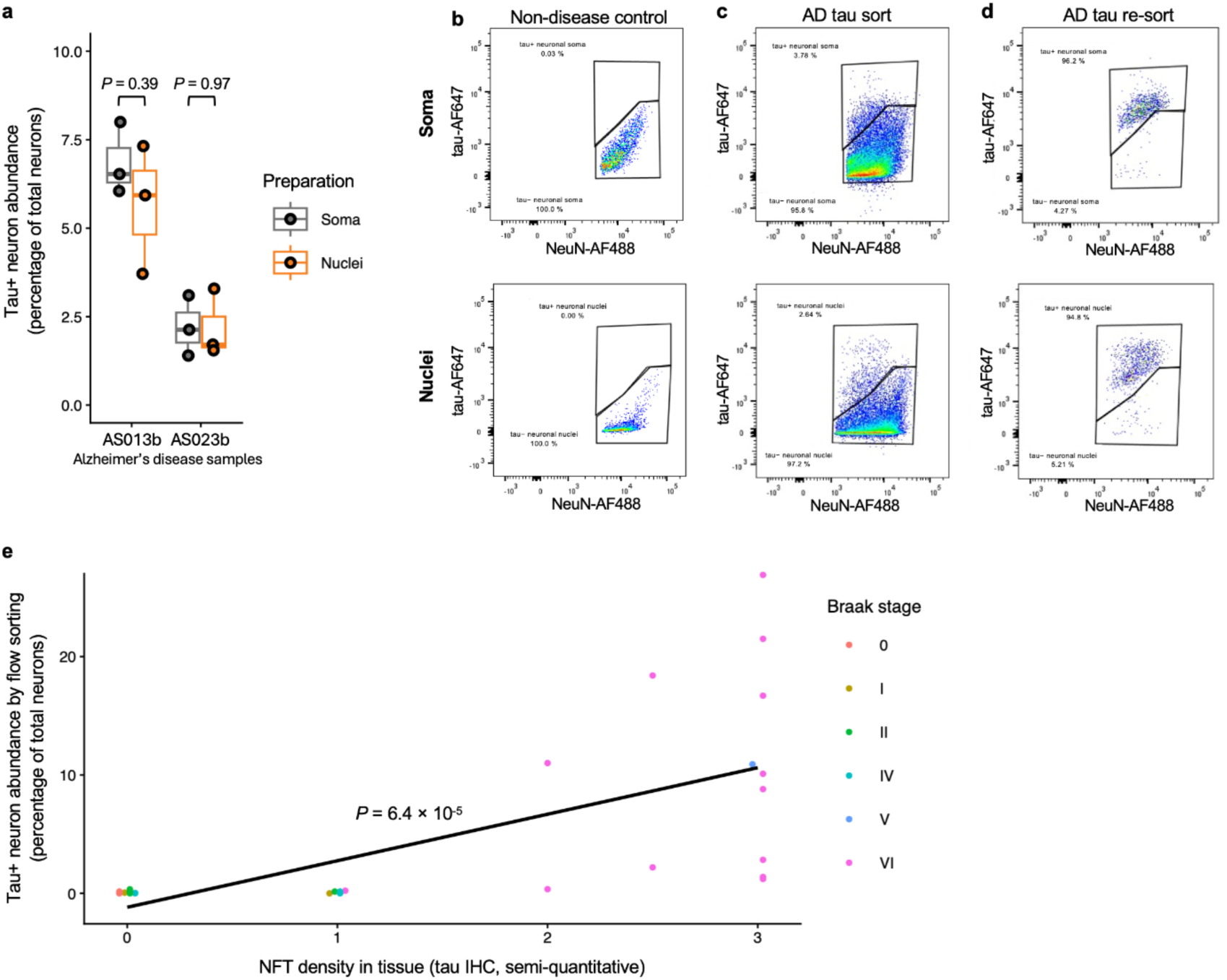
Detection capability of nuclear isolation for neurons bearing tau aggregates. **(a)** Proportion of neurons sorted as tau+, comparing isolated soma with isolated nuclei. Circles represent each of three replicates, from 2 different AD samples (AS013b and AS013b), prepared and analyzed in the same experiment. For each AD sample, nuclear and soma preparations were compared by Welch’s t-test. **(b)** FANS plots displaying NeuN+ neuronal nuclei and soma isolated from the same non-disease control sample, used to draw gates for tau sorting of AD samples. **(c)** FANS plots displaying NeuN+ neuronal nuclei and soma isolated from same AD sample, gated for tau positivity. The populations, denoted as tau+ neuronal nuclei or soma, were sorted and then rocked at 4° C for 10 minutes and then sorted again for tau positivity. **(d)** FANS plots displaying re-sorted tau+ nuclei and soma, originally sorted from the tau+ neuronal nuclei/soma gates displayed in (c). Sorting was performed with the same settings on the same instrument, with consistent tau+ gates across preparations. **(e)** Comparison of proportion of neuronal nuclei bearing tau aggregates between flow sorting and immunohistochemical analysis. The trendline shows linear regression (*P* = 6.4 × 10^-5^).

We next examined whether the tau signal was retained after post-sort handling by re-sorting a population of neurons that were previously sorted as tau+ following 10 minutes of rotation (**Figure 5c, 5d**). The sorted tau+ population of nuclei was similar to the tau+ population of soma, and both populations produced similarly consistent signal on re-sorting after this post-sort handling step, >90% tau+. These findings indicate that nuclei retain tau aggregate signal at a similarly high rate as prepared soma.

Having observed that nuclear preparation performs comparably to soma preparation for the isolation of tau+ neurons, we next studied how nuclear tau+ abundance correlates to NFT abundance in native brain tissue. We first measured the sorted proportion of tau+ neuronal nuclei from 30 prefrontal cortex samples spanning AD Braak stages. We then analyzed the NFT density on immunohistochemistry of these same cases, using available histological material from the contralateral prefrontal cortex of each brain. Comparing the proportion of tau+ neurons observed with flow cytometry to the NFT density on immunohistochemistry (IHC), we found a positive correlation (**Figure 5e**), with low-NFT samples showing minimal tau+ nuclei and higher-NFT samples showing more abundant tau+ nuclei. This finding suggests that tau+ nuclear recovery is associated with NFT abundance in native tissue, further supporting that tau+ sorted nuclei appear to represent neurons carrying aggregates such as NFTs. Although the extra-nuclear location of adherent tau may seem to predispose nuclei from NFT-bearing cells to lose tau signal at a higher rate than soma, these experiments demonstrate that nuclear tau signal is comparably sensitive to the tau signal observed in soma, which also supports the utility of the tau− nuclear population for comparison studies.

### Nuclear isolation enables rapid, high-yield approach to single-cell applications

With nuclear preparation of tau+ neurons performing comparably to soma preparation, we next tested the suitability of nuclear preparation for single-cell experimental workflows. Nuclear preparation methods have several reported potential advantages including speed and simplicity, which preserves RNA integrity upstream of snRNAseq applications with similar gene recovery and coverage to whole-cell RNAseq methods [13]. We directly compared the time required to perform single-nucleus and single-soma isolation protocols, measuring the time required to homogenize, centrifuge, stain, and sort 50,000 cells by FACS/FANS for each preparation. We found that, both during the initial preparation and during sorting, the nuclear isolation method required less time than the soma isolation method (**Figure 6a**). For time-sensitive applications, such as scRNAseq experiments where RNA integrity may decline with time, a single-nucleus FANS method may have an advantage over a less rapid FACS method.

**Fig. 6.**
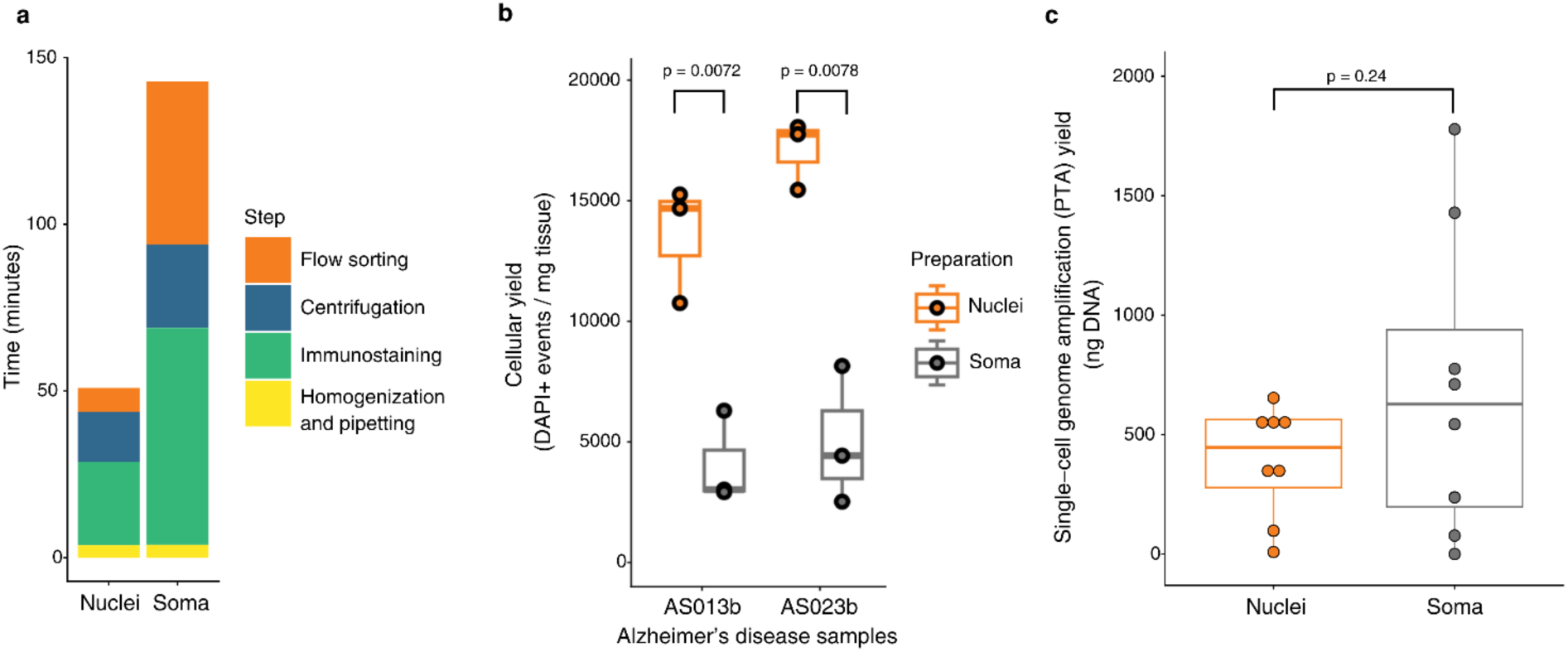
Comparison of nuclear and soma preparations from human brain. **(a)** Time required to perform nuclear and soma isolation methods. Stacked bars represent time required to perform individual steps (labeled with distinct colors), including homogenization and pipetting steps, centrifugation, immunostaining (including blocking, staining, and washing steps), and time required to sort 10,000 cells (DAPI+ events). **(b)** Cellular yields of the nuclear and soma isolation methods as determined by the number of cells (DAPI+ events) analyzed per mg of brain tissue input. Displayed are two AD cases (AS013b and AS023b), each with nuclear and soma isolation protocols performed in triplicate in the same experiment. Nuclear and soma preparation yields were compared by Welch’s *t*-test. **(c)**. Single-cell whole-genome amplification yields from single neurons isolated by nuclear or soma preparations. Sorted neurons, from nuclear or soma preparations, underwent amplification by PTA, then total DNA yield was determined. Genome amplification yields of nuclear and soma preparations were compared by Welch’s *t*-test.

We considered that the decrease in sorting time with nuclear preparation compared to soma preparation may reflect the relative cellular yields, so we evaluated the yield of each preparation (DAPI-positive flow sorting events per milligram of tissue input) and found that nuclear preparation yielded significantly greater cell counts (∼3-fold, *P* = 0.0072-0.0078, Welch’s *t*-test) (**Figure 6b**).

As these data suggest that nuclear preparation is faster and higher-yield than soma preparation, we next examined how the two preparations compared in a downstream application. We performed primary template-directed amplification (PTA) single-cell genome amplification and then assessed amplified DNA yield. Single neurons isolated from both preparations, nuclear and soma, are capable of undergoing genome amplification, with no significant difference in the mean DNA yields (*P* = 0.24, Welch’s *t*-test) (**Figure 6c**). Indeed, the suitability of tau-sorted nuclei for downstream single-cell genome sequencing has enabled genomic investigation of tau+ neurons [17]. Together, these comparison studies demonstrate that nuclear preparation enables downstream application similarly to soma preparation while reducing both processing time and tissue input requirements.

## Discussion

We have developed a method to separate individual neuronal nuclei based on their pathological tau status in AD brain tissue, building on the unexpected observation that isolated nuclei carry signal from cytoplasmically localized tau. The tau signal utilized here for the separation of nuclei appears to reflect the presence of deposited tau from that individual cell adhering to its nucleus, rather than intranuclear tau or nonspecific dissociated tau, which we have delineated in a series of observations: (1) tau signal in isolated nuclei reflects the tau accumulated in AD, as evidenced by the signal enrichment in disease compared to controls, and by the specificity indicated in mixed-sample experiments; (2) the extranuclear localization of tau on isolated nuclei mirrors the predominant histologic site of tau accumulation, and may be explained by reports of tau adherence to the nuclear pore complex [11]; (3) nuclear preparations produce similar abundances of tau+ neurons as somas from the same brain tissues, further suggesting that isolated tau+ nuclei derive from cytoplasmic aggregates such as NFTs.

The mixed-sample experiments illustrate a high degree of enrichment and biological specificity in the populations of tau+ sorted nuclei. Two different mixture approaches, human-human with bulk exome sequencing allele fraction readouts and human-mouse with snRNAseq readouts, each showed highly similar findings in the specificity of tau+ nuclei for AD neurons. These molecular findings corroborate the visual microscopic finding of tau adhering to tau+ sorted nuclei. We also considered the possibility that the tau− nuclear population includes false negatives, where nuclei from some NFT-bearing neurons may appear as tau− nuclei due to the loss or lack of adherent tau during nuclear isolation. Microscopy experiments, while indicating that the labeled tau signal was adherent and extranuclear, showed variation in the retention of tau aggregates on the nucleus, raising the concern that low or minimal retention could produce false tau− assignment of some nuclei. However, nuclear preparations performed similarly to soma preparations in tau+ and tau− sorting abundance, and the relative proportions of tau-sorted nuclei aligned with histopathological NFT observations, providing support that tau− sorted neuronal nuclei primarily originate from neurons lacking tau tangles. Furthermore, with tau− neurons constituting the large majority of any preparation we have observed, any nuclei falsely assigned as tau− would be outnumbered by true tau− nuclei. Together, these findings indicate that the tau+ and tau− sorting assignments each robustly represent the original tau pathology status of neurons, allowing for reliable comparative analyses between these populations.

Given that nuclear preparation allows the isolation of NFT-bearing neurons similarly to soma preparations, we directly compared the performance of these approaches, finding that nuclei could be prepared and sorted more quickly and produced a greater cellular yield. This allows a greater number of cells to be sorted from less tissue, preserving tissue samples and allowing for higher sorting throughput. Additionally, the reduction in time achieved by sorting nuclei may preserve nucleic acid quality, which could be advantageous for downstream studies with time-sensitive protocols, such as single-cell genomic studies. Nuclear preparation may also offer a more homogeneous output, with soma preparations yielding a mixture containing 20-50% well-preserved soma [29]. We found that nuclei and soma performed comparably with no significant difference in cellular DNA amplification yield.

Among the four anti-tau antibodies that we tested, each of which enabled separation of tau+ nuclei, we focused this study on an antibody that is highly selective for tau and directed against a specific tau epitope that is phosphorylated relatively early in disease progression, S404 [12, 42]. This study did not evaluate other properties and forms of tau, such as soluble tau or intranuclear tau. In AD, tau is hyperphosphorylated, which is associated with aggregation into NFTs [40] and informed our focus on the tau(P-S404) antibody to target NFT-bearing neurons. Although multiple antibodies, including those targeting phospho-tau and total tau, appear to enable the separation of similar populations of nuclei, further studies would be necessary to confirm if these multiple antibodies are identifying the same population of NFT-bearing nuclei.

While sorted nuclei can show tau pathology on par with soma preparations, with more rapid processing and similar genomic application compatibility, they still carry certain experimental limitations. Sorted nuclei appear to capture tau aggregates by virtue of their adhesion to the outside of the nucleus, but this may only work for higher order tau assemblies and nuclei may not retain soluble tau species such as oligomers, nor would nuclei be expected to carry other types of cytoplasmic contents. Sorted nuclei also lack spatial context, such that applications that can be performed in situ may provide additional geographic information. Nonetheless, sorting of tau+ nuclei has specific advantages over spatial approaches, especially in the enrichment of rarer populations, such as tau+ cells themselves or specific cell subtypes.

This study demonstrates the isolation of individual neuronal nuclei based on single-cell tau pathology. While previous methods have compared NFT-bearing and NFT-free soma, the method described here enables the comparison of nuclei, based on pathological tau status at single-nucleus resolution. We find that nuclear isolation is generally simpler, faster, and produces higher yield than soma preparation, preserving nucleic acid quality and allowing for comparative studies. The isolation of nuclei from neurons carrying tau aggregates could be paired with various downstream methods, including genomics, transcriptomics, and epigenomics. In a separate study, we have applied this method to study single-neuron somatic genomes in Alzheimer’s disease [17]. We envision that this tau-based nuclear isolation method may facilitate diverse approaches to elucidate the cause and effect of heterogeneous tau misfolding patterns in AD and other tauopathies.

## Acknowledgements

Human tissue was obtained from the Massachusetts Alzheimer’s Disease Research Center (1P30AG062421-01) and other tissue banks, and we thank the donors of human tissue and families for their invaluable contributions for the advancement of science. We thank Jose Gonzalez, Patrick Dooley, Tessa Connors, and Angelica Goana for assistance with tissue procurement. We thank Chris Walsh for helpful discussions. We thank Inma Cobos for providing the soma preparation protocol and advice, and we thank Marcos Otero-Garcia for helpful discussions.

M.B.M. was supported by NIH Director’s New Innovator Award DP2 AG086138, R01 AG082346, K08 AG065502, Doris Duke Foundation Clinical Scientist Development Award 2021183, the donors of the Alzheimer’s Disease Research program of the BrightFocus Foundation A20201292F, and the Brigham and Women’s Hospital Program for Interdisciplinary Neuroscience through a gift from L. and T. Rand. A.Y.H. was supported by R56 AG079857, R01 AG088082, and the Alzheimer’s Association Research Fellowship. B.J. and G.Y.K. were supported by the Brigham and Women’s Hospital Pathology Robbins Memorial Award.

## Author Contributions

M.B.M. conceived and designed the study. S.M.N., K.S-M.B., L.J, A.G.C, S.L.K., B.N.R., M.B.M., and S.W. performed nuclear isolation and single-neuron sorting experiments. S.M.N. performed immunofluorescence, and with advice and assistance from X.Q. B.T.H., D.H.O., M.P.F., and M.B.M. provided clinico-pathologic analysis and selection of disease cases. B.J. and A.Y.H. performed analysis, and Z.Z. provided advice, on the mixing experiments. D.S. and E.L.H. analyzed immunohistochemistry, with input from D.H.O. N.A.J., G.Y.K., E.L.O., Y.L.M., and M.K. assisted with data interpretation. M.B.M. supervised the study. S.M.N., K.S-M.B., A.G.C., L.J, and M.B.M. wrote the manuscript, with input from A.Y.H. and B.J.

