## Supplemental Information for "Isolation of individual neuronal nuclei by single-cell tau pathology in Alzheimer’s disease"

**Supplementary Information** for Naik *et al*.
“Isolation of individual neuronal nuclei by single-cell tau pathology in Alzheimer’s disease”

**Table S1. Case information for human brain tissue.** Separate Excel file.

**Figures S1-S4.** Within this document.

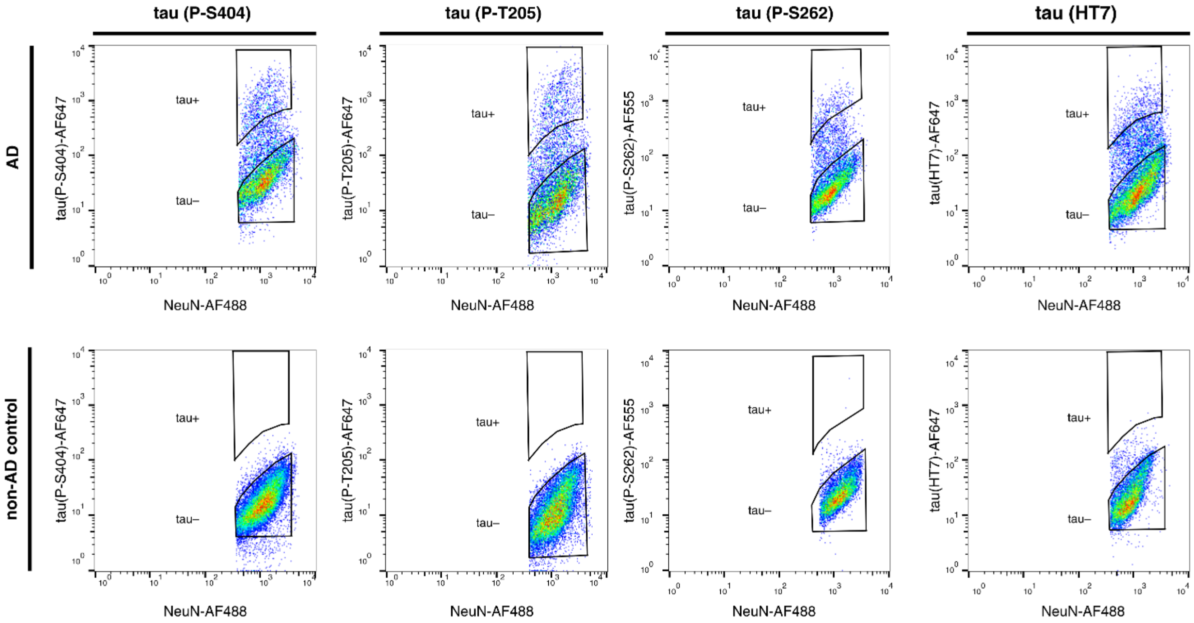


**Fig. S1 FANS separation of tau+ nuclei using different anti-tau antibodies.** Representative FANS plots of NeuN+ neuronal nuclei from AD (top) and non-AD control (bottom) brain. FANS plots of tau-AF647 vs. NeuN-AF488 are used to separate tau+ neuronal nuclei from tau− neuronal nuclei. For each case, separation is demonstrated with four different anti-tau antibodies on the same tissue sample: (from left to right) an antibody directed against tau phosphorylated at serine 404 (tau(P-S404)), an antibody directed against tau phosphorylated at threonine 205 (tau(P-T205)), an antibody directed against tau phosphorylated at serine 262 (tau(P-S262)), and a total tau antibody, tau(HT7).

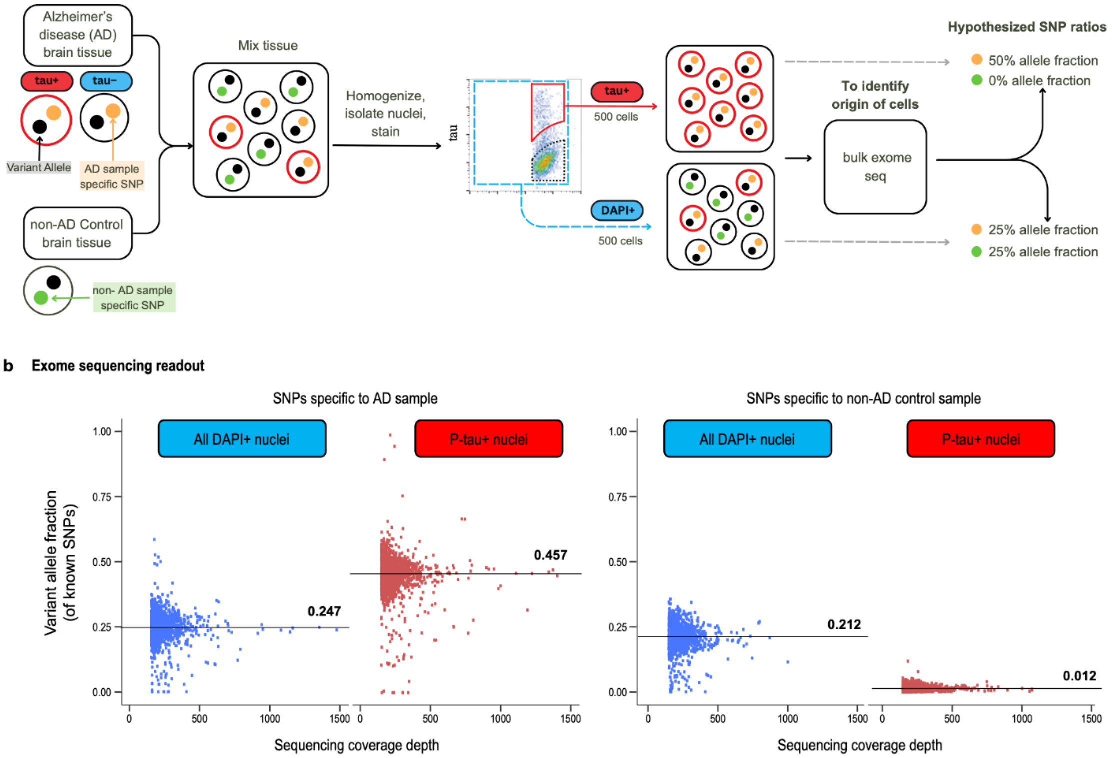


**Fig. S2 Bulk exome sequencing mixing experiment layout and sequencing analysis.**
**(a)** Experimental outline. Frozen postmortem tissue from AD human brain was mixed with frozen postmortem tissue from non-AD control human brain. Samples were homogenized together, and nuclei were isolated and sorted according to tau status by FANS. 500 DAPI+ (input mixed population) and 500 tau+ neuronal nuclei were studied as two separate pools. Tau+ and DAPI+ sorted neuronal nuclei were subjected to PTA whole-genome amplification followed by bulk exome sequencing. At each experimental step, the schematic drawings depict the relevant cellular populations and expected results, for the hypothesized scenario of tau flow sorting signal being specific to the original cell. Orange dots represent heterozygous SNPs specific to the AD sample, green dots represent heterozygous SNPs specific to the non-AD control sample, and red circles represent adherent tau and indicate tau+ nuclei.
**(b)** The variant allele fraction of SNPs specific to the AD sample and SNPs specific to the non-AD control sample were determined for DAPI+ and tau+ populations. Colored dots represent individual SNPs at their detected variant allele fraction, with black lines marking the allele fraction of peak signal intensity. Tau+ nuclei show substantial enrichment in SNPs from the AD sample and are markedly depleted in SNPs from the non-AD control sample.

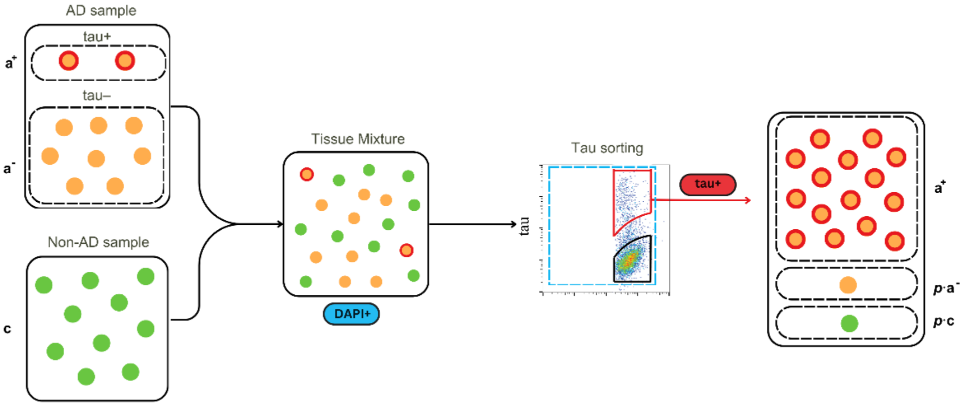


**Fig. S3 Schematic depiction of potential outcomes and statistical evaluation of mixing experiments.** Schematic depicting the potential outcomes of the bulk exome sequencing mixing experiment for statistical testing. Orange dots represent heterozygous SNPs specific to the AD sample and green dots represent heterozygous SNPs specific to the non-AD control sample. Red circles represent adherent tau and indicate tau+ nuclei. From left to right, the figure depicts the initial AD and non-AD samples, the composition of cells after mixture (profiled by the DAPI+ population, representing the input nuclear population before tau sorting), and then the sorted tau+ population. $a^+$, $a^-$, and c are variables that represent the abundances of the AD tau+ ($a^+$), AD tau– ($a^-$), and the non-AD control (c) cellular populations. $p$ refers to the false positive rate (see Materials and Methods). In one mixing experiment, the non-AD sample is distinguished by SNPs differing between human genotypes, while the scRNAseq mixing experiment used mouse-human variant differences to distinguish the samples.

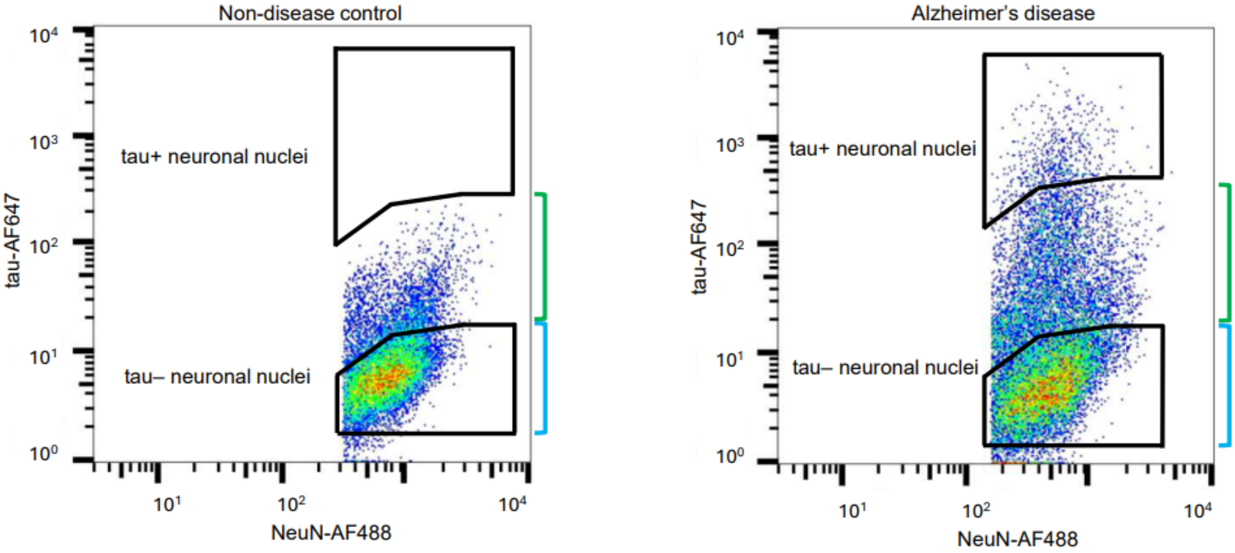



$$\frac{\text{Distance between top of dense tau– region and bottom of tau+ gate}_{\text{non-disease control}}}{\text{Vertical spread of dense tau– region}_{\text{non-disease control}}} = \frac{\text{Distance between top of dense tau– region and bottom of tau+ gate}_{\text{AD}}}{\text{Vertical spread of dense tau– region}_{\text{AD}}}$$

**Fig. S4 Strategy for standardization of tau+ gating across AD cases and non-disease controls.** This schematic depicts an empirical approach for standardized gate-drawing of tau+ populations across samples to control for experimental variation in tau signal spread in isolated neuronal nuclei. We typically perform a non-disease control sample in parallel in the same experiment as disease samples, enabling the drawing of a high-confidence tau+ gate above the distribution of signal in the non-disease control sample (*left*). While we recommend the use of a standardized gating strategy relative to a non-disease control whenever feasible, experimentalists may adapt elements of this approach as dictated by practical considerations. One may consider an alternate tau+ gate-drawing strategy that utilizes data from previously assayed non-disease control samples, though gating relative to parallel control samples may improve consistency across experiments. In this method, beginning with the non-disease control sample, the vertical spread in datapoints of the densest signal area is determined (*left* plot, blue bracket), which coincides with the gate drawn to represent the tau– population. The lower boundary of the tau+ gate is then drawn to exclude all events occurring in the control sample, leaving an intermediate zone that is not included in either the tau– or tau+ gate. The difference between the highest point of the dense tau– region and the lower boundary of the tau+ gate is determined, representing the spread of background slightly elevated tau signal events in the non-disease control sample (*left* plot, green bracket). We then calculate the ratio between green and blue brackets (typically in pixels on a logarithmic tau signal y-axis). In subsequently analyzed disease samples, the AD sample dense signal spread (*right* plot, blue bracket) and control sample green:blue ratio (left plot) are utilized to determine the length of the green bracket (right plot) to draw the lower boundary of the tau+ gate. This calculation is represented by the equation below the plots, where 3 variables can be empirically determined and the 4th (*right*, green) can be solved. Examination of multiple non-disease control samples, and determining the mean ratio, may further aid in the reliability of this method.
